# SmATG4 dependent processing reshapes the SmATG8 interactome in the filamentous fungus *Sordaria macrospora*

**DOI:** 10.64898/2026.12.16.774477

**Authors:** Svenja Groth, Kerstin Schmitt, Oliver Valerius, Stefanie Pöggeler

**Affiliations:** Institute of Microbiology and Genetics, Department of Genetics of Eukaryotic Microorganisms, Georg-August-University Göttingen, Göttingen, Germany; Institute of Microbiology and Genetics, Service Unit LCMS Protein Analytics at the Center for Molecular Biosciences (GZMB), Georg-August-University Göttingen, Göttingen, Germany

**Keywords:** ascomycete, ATG4-dependent processing, eGFP-pulldown, macroautophagy, mass spectrometry coupled to liquid chromatography (LCMS), NBR1, pexophagy, selective autophagy, ubiquitin-like conjugation system

## Abstract

Macroautophagy is a conserved catabolic pathway that delivers cellular constituents for vacuolar degradation and is orchestrated by the ubiquitin-like protein ATG8. ATG4-mediated processing of ATG8 is required for its conjugation to phosphatidylethanolamine (PE) and thus membrane association. However, how this single cleavage affects ATG8 interactions remained unclear. In the filamentous fungus *Sordaria macrospora*, we compared interactomes of eGFP-tagged SmATG8 pulled down from strains with intact or defective SmATG4-mediated processing. Both interactomes share proteasome and retromer subunits as putative interactors. Unprocessed SmATG8 specifically enriched a broader range of proteins, e.g. the selective autophagy receptor SmNBR1, SmATG26, SmATG2, and components of casein kinase CK2, ribosome-associated quality control and the COPI coat. In contrast, processed SmATG8 specifically enriched the ATG8-activating E1-like SmATG7 and the ATG8-conjugating E2 enzyme SmATG3, as well as actin-capping proteins and putative cargo. Our data indicate that SmATG8 interactions depend on its processing status, possibly reflecting a transition from a regulator-binding hub into a membrane-conjugation hotspot.

## Introduction

Filamentous fungi are a versatile group of organisms ranging from pathogens to biotechnologically relevant species [1,2]. Therefore, a better understanding of the life cycle of filamentous fungi may contribute to the development of antifungal drugs and the improvement of biotechnological processes.

The model fungus *Sordaria macrospora* is a haploid and homothallic, i.e. self-fertile, ascomycete. Thus, no mating partner is needed for sexual reproduction. Since *S. macrospora* produces only sexual spores, asexual development cannot be triggered accidentally during experiments. These features make *S. macrospora* a beneficial model for studying sexual development [3,4].

One process crucial for sexual development and thus fruiting body formation in *S. macrospora* is macroautophagy/autophagy, in the following termed autophagy, a conserved subcellular process involved in the degradation of excess or damaged cellular components [4–8]. During autophagy, a diverse set of proteins is recruited to the phagophore assembly site (PAS), from where a double-membrane expands to form the phagophore. The phagophore then closes to generate a double-membraned vesicle, termed the autophagosome, which sequesters a portion of the cytosol. Subsequently, the autophagosome fuses with the vacuole, resulting in a single-membrane autophagic body which is degraded and the resulting breakdown products are reused [9]. This basic principle applies to all forms of autophagy. However, while during non-selective bulk autophagy random cytoplasmic components are engulfed and degraded to overcome nutrient limitations, selective autophagy targets only specific cargo [10].

Although autophagy occurs in all eukaryotes, studies of the unicellular fungus *Saccharomyces cerevisiae* often serve as a basic framework for understanding autophagic mechanisms [11]. In *S. cerevisiae*, a class of proteins termed autophagy-related (ATG) proteins is crucial for various steps of autophagy. To date, over 40 different ATG proteins are known; however, only 20 ATG proteins belong to the core autophagic machinery used in every autophagic process, while the remaining ones are process specific [12,13]. Among the core autophagic machinery there are proteins belonging to two ubiquitin-like conjugation systems [14–16]. In one system, the ubiquitin-like ATG12 is activated by the E1-like ATG7. Subsequently, ATG12 is transferred to ATG10, which performs an E2-like function. Finally, ATG12 is conjugated to ATG5 in a constitutive and irreversible process. ATG12-ATG5 then forms a complex with ATG16 (ATG12-ATG5∼ATG16) and acts as an E3-like ubiquitin ligase complex [14,16]. In the second system, ubiquitin-like ATG8 needs to be processed by the protease ATG4 to expose a C-terminal glycine residue [15,16]. This mechanism is conserved and also present in *S. macrospora*, where SmATG8 is processed by SmATG4. Here, the C-terminal glycine residue of SmATG8 is exposed by cleaving of the terminal “DFETA” motif [6]. Processed ATG8 is activated by the E1-like enzyme ATG7, transferred to the E2-like ATG3, and subsequently conjugated to the lipid phosphatidylethanolamine (PE). In this process, ATG12-ATG5∼ATG16 acts as the E3-like enzyme by interaction of ATG12 with ATG3. In contrast to ATG12-ATG5, ATG8-PE can be deconjugated by the protease ATG4 [15,16]. Both conjugation systems localize to the PAS and although ATG8 lipidation is a downstream event in the core autophagy machinery, it has diverse functions, including positive feedback loops on upstream core autophagy components [17].

Beyond its interactions with core components of the autophagy machinery, ATG8 associates with a diverse array of proteins implicated in both autophagic and non-autophagic processes. Among these interactors are selective autophagy receptors, which confer cargo specificity to distinct selective autophagy pathways through direct recognition and binding of their respective cargo [18]. One broadly acting selective autophagy receptor is neighbor of BRCA1 gene 1 (NBR1). Although NBR1 orthologs are absent from *S. cerevisiae*, they are widely conserved across the eukaryotic domain, including *S. macrospora*, where NBR1 has been shown to play a critical role in pexophagy, the selective autophagic degradation of peroxisomes [8,19].

The essential role of autophagy in *S. macrospora* development has been demonstrated by the phenotypes of strains lacking SmATG8 or its key interactors. Deletion of *Smatg8* or S*matg4* results in sterility and reduced vegetative growth rates, whereas deletion of *Smnbr1* severely impairs sexual development [6,8]. Moreover, deletion of *Smatg7* appears to be lethal [5]. However, it remains unclear to what extent the interaction profile of SmATG8 is influenced by SmATG4-mediated processing. Thus, we aimed to investigate differences in the SmATG8 interactome under pre-processing (SmATG4-deficient) and post-processing (SmATG4-competent) conditions in this study. To this end, we performed comparisons between a SmATG4-competent and a SmATG4-deficient strain with enhanced green fluorescent protein (eGFP)-trap co-immunoprecipitation (co-IP) experiments, using eGFP-SmATG8 as bait fusion protein.

## Results and Discussion

### The experimental setup allows for a differentiation between pre- and post-processing SmATG8 interactomes

To explore the orchestration of the SmATG8 conjugation system in *S. macrospora*, we aimed to assign eGFP-SmATG8 co-enriching proteins into three groups: SmATG8 pre-processing associated, SmATG8 post-processing associated, and SmATG8 processing-independent. To differentiate between pre- and post-processing specific interactions, we compared two strains that ectopically (ect) express eGFP-SmATG8, (i) the SmATG4-deficient strain ΔSmatg4::egfp-Smatg8^ect^ (non-processing), and (ii) the complementation strain ΔSmatg8::egfp-Smatg8^ect^ (native, processing). In the ATG4-deficient strain, SmATG8 (native and eGFP tagged) cannot be conjugated to PE and all downstream steps are impaired (Fig. 1A, left panel). Therefore, this strain allows the analysis of the SmATG8 interactome in its pre-processed state. In contrast, the ATG4-wild-type strain constitutively supports cleaving of the C-terminal “DFETA” motif, leaving eGFP-SmATG8 with an exposed glycine residue [6]. The processed eGFP-SmATG8 can then be conjugated to PE and subsequently anchored in the PAS (Fig. 1A, right panel). We assume processed SmATG8 as the dominant form in the ΔSmatg8::egfp-Smatg8^ect^ strain so that this strain could serve as post-processing SmATG8 reference in the comparison. Furthermore, co-enriched proteins specifically present in both strains were considered processing-independent. To account for potential background noise, especially proteins that bind unspecific to eGFP, we used a strain expressing free eGFP (wildtype::egfp^ect^) as control. After eGFP-trapping, eluates were applied to polyacrylamide gel electrophoresis (PAGE) for protein separation/fractionation followed by trypsin in-gel digestion. Peptides were then analyzed with mass spectrometry coupled to liquid chromatography (LCMS).

**Figure 1.**
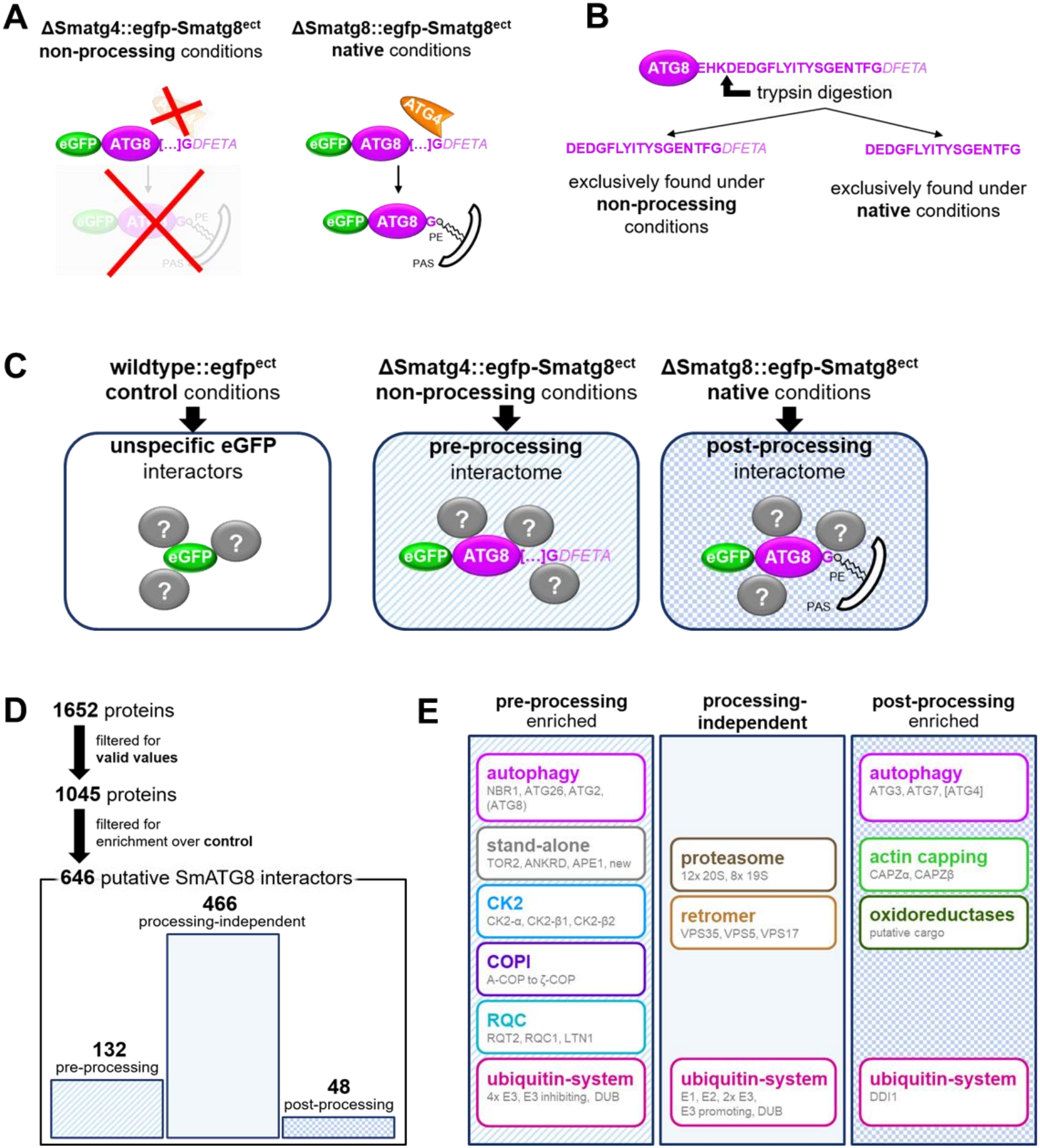
Experimental setup, proof of concept, and overview of SmATG8 co-enriched proteins. (A) Strains used for the eGFP-SmATG8 pulldowns. ΔSmatg4::egfp-Smatg8^ect^ expresses native as well as eGFP-SmATG8 but lacks SmATG4, so eGFP-SmATG8 cannot be processed and downstream steps are blocked. In ΔSmatg8::egfp-Smatg8^ect^, eGFP-SmATG8 replaces native SmATG8 and is processed by SmATG4. (B) Trypsin digestion produces a C-terminal SmATG8 peptide of 22 amino acids (unprocessed) or 17 amino acids (processed). Each was detected only in the strain indicated. (C) Interactome represented by each strain; wildtype::egfp^ect^, expressing free eGFP, served as control for unspecific binding. (D) Data processing: valid-value filter (three valid values in at least one strain), enrichment over the free eGFP control (Student’s T-test, FDR = 0.05, s0 = 0.1), and comparison of the two sample strains (Student’s T-test, FDR = 0.01, s0 = 2). (E) Selected co-enriched proteins grouped by function (boxes; colors as in Fig. 3) and by processing-(in)dependent enrichment. Bait SmATG8 in parentheses, since it is itself enriched to some degree under pre-processing conditions; SmATG4 in square brackets because it is deleted in the non-processing strain; stand-alone describes proteins without association to the other groups; TOR2, target of rapamycin 2; ANKRD, ankyrin repeat domain-containing protein; APE1, aminopeptidase 1; new, no homolog found.

**Figure 1.**
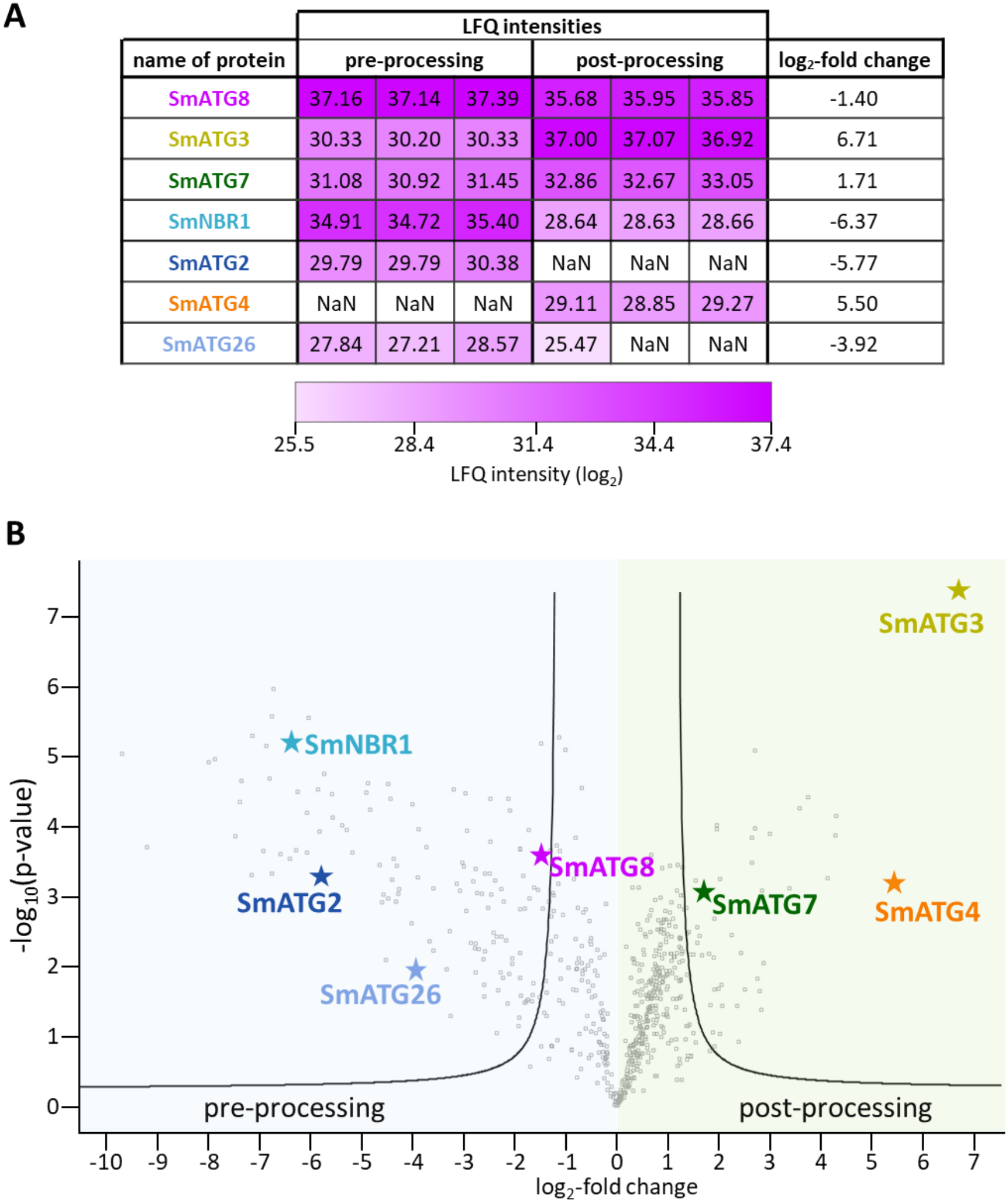
Autophagy proteins captured and enriched under pre- and/or post-processing conditions. (A) For every protein the protein name and the LFQ intensities for all replicates of both conditions (pre- and post-SmATG8 processing) are indicated. LFQ intensities are color coded, scale as depicted (scale over all LFQ values in this figure and Table 1). For LFQ values of free eGFP control see Table S2. Additionally, the log_2_-fold changes are given. Negative values indicate enrichment under pre-processing conditions, positive values indicate enrichment under post-processing conditions. (B) Volcano plot analysis to depict pre- and post-processing enriched candidates. On the x-axis the graph plots the differences in LFQ intensities (log_2_ transformed) of pre-processing as compared to post-processing conditions and vice versa. On the y-axis the graph plots the −log_10_(p-value). Proteins significantly enriched in one or the other condition are depicted above the respective black significance threshold line (FDR = 0.01, s0 = 2). The directly autophagy associated proteins mentioned in the text are labeled with stars.

To validate the experimental setup, we evaluated the SmATG8 peptides identified with LCMS. Common SmATG8 peptides of all replicates of the two eGFP-SmATG8 expressing strains confirmed the comprehensive capture of the bait fusion protein from both strains. The unprocessed and processed forms of SmATG8 differ in the presence or absence of the protein’s C-terminal DFETA motif. The very C-terminal trypsin cleavage site of SmATG8 is located 17 amino acids upstream of the DFETA motif. Hence, it was possible to distinguish the respective C-terminal exterior peptides (shortened and full-length) by LCMS. All three LCMS replicates of the ΔSmatg4::egfp-Smatg8^ect^ strain showed the full-length peptide, while the shortened one was not detected. In contrast, all three replicates of the ΔSmatg8::egfp-Smatg8^ect^ strain showed the shortened peptide, while the full-length one was not detected (Fig. 1B). These findings validate our experimental setup using the ΔSmatg4::egfp-Smatg8^ect^ strain for a pre-processing SmATG8 situation and the ΔSmatg8::egfp-Smatg8^ect^ strain for a post-processing SmATG8 situation (Fig. 1C). Comparison of eGFP-SmATG8 co-IP LCMS data of both strains principally allows for the identification of proteins co-enriched with SmATG8 independently of its processing. Importantly, ΔSmatg4 strains are sterile [6] and blocking SmATG8 processing is expected to severely impair autophagy. Thus, the protein associations observed in ΔSmatg4::egfp-Smatg8^ect^ may also reflect changes in the steady-state proteome or the accumulation of stalled PAS-proximal proteins. These potential indirect effects must therefore be kept in mind when interpreting differences between the two conditions.

After validating the setup, we inventoried and classified the identified proteins (Fig. 1D). In total, we identified 1652 proteins, of which 1045 passed the valid value filtering criterion (see Table S1). In the next step, we performed a Student’s T-test (false discovery rate [FDR] = 0.05, s0 = 0.1) and identified 646 proteins significantly enriched in either pre-processing, post-processing or both strains in comparison to the free eGFP control (see Table S2). Thus, those proteins are SmATG8 co-enriched, and therefore putative SmATG8 interactors. We further classified the putative SmATG8 interactors using a second Student’s T-test (FDR = 0.01, s0 = 2; visualized as a volcano plot) to identify differentially abundant proteins between the pre- and post-processing strain. This analysis revealed 466 proteins with no significant difference, i.e. processing-independent enrichment, 132 proteins with a pre-processing specific enrichment, and 48 proteins with a post-processing specific enrichment (Tables S3, S4, S5, respectively). Thus, approximately 28 % (180 of 646 proteins) of all eGFP-SmATG8 enriched proteins showed an enrichment in dependence of the SmATG8 processing state.

In a next step, we characterized the putative SmATG8 interactors. Each protein is defined by its respective *S. macrospora* identifier (SMAC-number). For yet undescribed proteins we used an automated basic local alignment search tool for proteins (BLASTp) pipeline to search for homologs. Hits for proteins that we considered biologically interesting were verified by manual BLASTp analysis. Since e-values of all hits were below 1e-5, a name based on the respective homolog will be used throughout the text to describe each protein (for BLASTp details and SMAC-to-name association see Table S6). Using the BLASTp homology analysis, we grouped proteins according to their functional association and their processing-(in)dependent enrichment (Fig. 1E). Processing-independently captured proteins, i.e. proteins captured similarly from both strains, included 20 subunits of the 26S proteasome and three subunits of the retromer complex. Pre-processing specific captures comprised the autophagy proteins SmNBR1, SmATG26, and SmATG2, all three casein kinase 2 (CK2) subunits, all seven coat protein complex I (COPI) subunits, and three ribosome-associated quality control (RQC)-associated proteins. Post-processing specific captures comprised the autophagy proteins SmATG3 and SmATG7, as well as F-actin-capping subunits, and eight oxidoreductases. Proteins associated with the ubiquitin system were found in all three groups with a preference to pre-processing. This overview indicates that functionally related proteins (e.g. of one complex) tend to share the same experimental enrichment pattern.

When interpreting the pre-processing specific enrichment, it has to be taken into account that the bait SmATG8 itself was enriched under pre-processing conditions to some degree (Fig. 2). This could e.g. be caused by increased cellular abundance when processing and subsequent downstream steps are inhibited in the ΔSmatg4::egfp-Smatg8^ect^ strain or by impaired pull-down capacity of PE-conjugated SmATG8 in the ΔSmatg8::egfp-Smatg8^ect^ strain. Thus, we additionally “normalized” the pre-processing specifically enriched proteins to the strain-specific tendency of the bait protein (Table S4). Thereby, the log_2_-fold change of SmATG8 was subtracted from the log_2_-fold change of the pre-processing enriched proteins, resulting in a bait enrichment-balanced fold change. Proteins with adjusted fold changes beyond the minimum enrichment value were deemed “robust” (76 of 132). Importantly, the classification only states a putative impact of the SmATG8-enrichment on the enrichment of associated proteins but it cannot prove this impact. Thus, “non-robust” does not necessarily indicate a “false-positive” result. Post-processing enriched proteins were not tested in this way, because the same treatment can only increase their log_2_-fold change values and thus the current values are probably conservative values.

**Figure 2.**
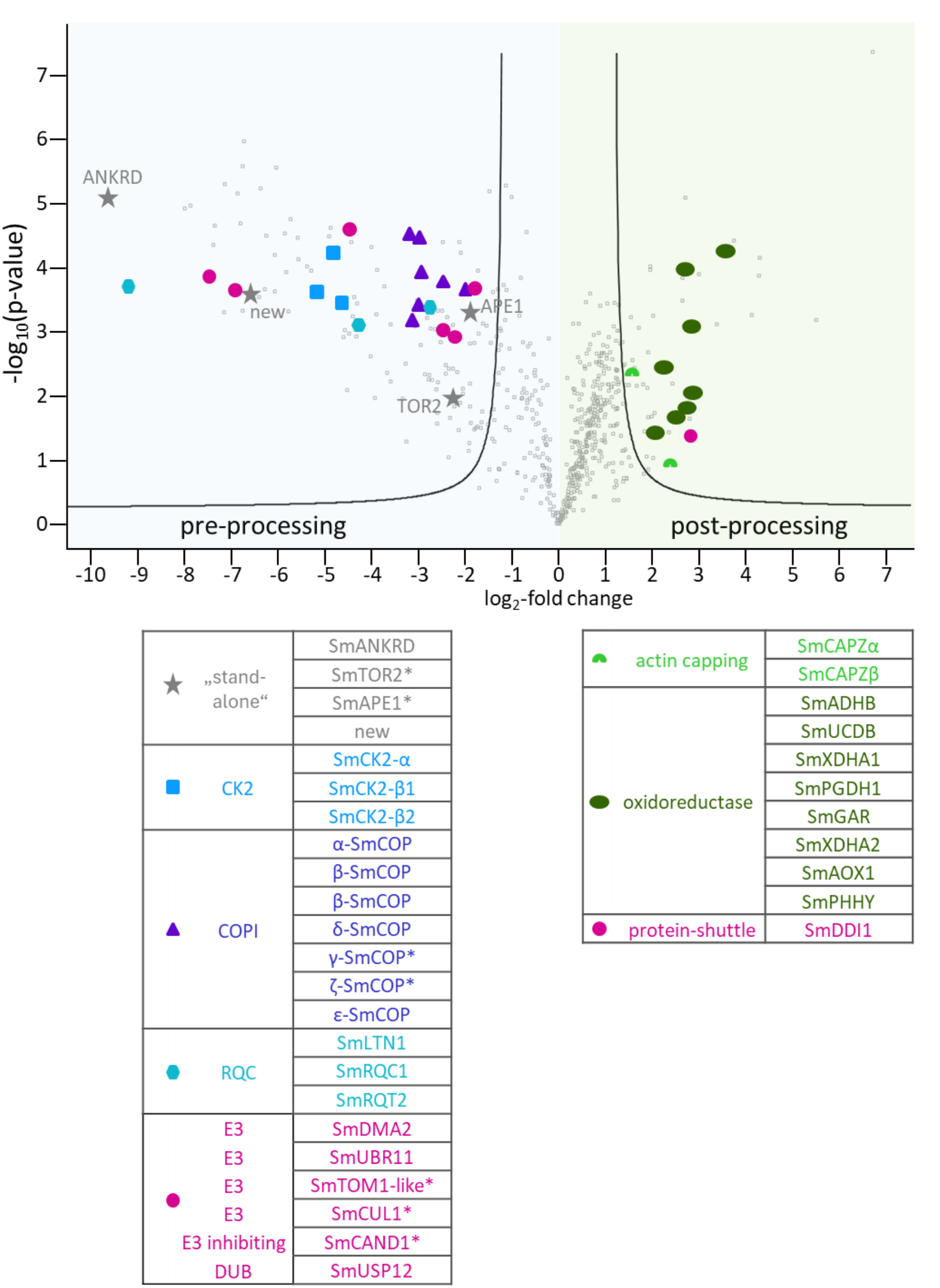
Proteins enriched under pre- or post-SmATG8-processing conditions. Volcano plot analysis to depict pre- or post-processing enriched putative SmATG8 interactors. On the x-axis the graph plots the differences in LFQ intensities (log_2_ transformed) of pre-processing as compared to post-processing conditions and vice versa. On the y-axis the graph plots the −log10(p-value). Proteins significantly enriched in one or the other condition are depicted above the respective black significance threshold line (FDR = 0.01, s0 = 2). The biologically interesting candidates named in the text are labeled as depicted beneath the volcano plot (grey = “stand-alone” candidates, blue = CK2 components, purple = COPI components, turquoise = RQC components, pink = ubiquitin associated proteins, light green = actin capping proteins, dark green = oxidoreductases). Proteins marked with an asterisk are flagged as non-robust for pre-processing enrichment when taking the SmATG8 enrichment into account.

### Subunits of the 26S proteasome and the retromer are putative processing-independent SmATG8 interactors

To identify putative processing-independent SmATG8 interactors, we looked for proteins captured commonly from the two investigated strains. Among these are proteins belonging to two functional complexes (Fig. 1E, Table 1; for more details see Tables S3, S6, S7). One is the 26S proteasome, a large complex for the degradation of ubiquitinated proteins, thus helping to maintain protein homeostasis [20] – 20 subunits were identified [21]. The other is the retromer, a protein complex that helps to transport and recycle proteins from endosomes back to the trans-Golgi network or the cell surface, thereby preventing their degradation in vacuoles [22] – three subunits were identified [23]. Thus, proteasome subunits and proteins associated with retromer-mediated trafficking were captured independent of the SmATG8 processing state.

**Table 1.** Putative processing-independent SmATG8 interactors.

|  |  |  |  | **LFQ intensities** |  |  |  |  |  |  |
| **complex** |  |  | **name** | **pre-processing** |  |  | **post-processing** |  |  | **log<sub>2</sub>-fold change** |
|---|---|---|---|---|---|---|---|---|---|---|
| **26S proteasome** | **20S** core | **α**-subunits | SmPSA1 | 27.15 | 27.25 | 27.00 | 27.88 | 27.77 | 27.45 | 0.57 |
|  |  |  | SmPSA2 | 27.13 | 27.31 | 26.83 | 28.06 | 28.04 | 27.66 | 0.83 |
|  |  |  | SmPSA3 | 27.06 | 27.18 | 26.97 | 27.44 | 27.42 | 27.19 | 0.28 |
|  |  |  | SmPSA4 | 26.81 | 27.02 | 26.77 | 27.48 | 27.45 | 27.26 | 0.53 |
|  |  |  | SmPSA5 | 27.24 | 27.56 | 27.27 | 28.39 | 28.31 | 27.87 | 0.83 |
|  |  |  | SmPSA6 | 26.69 | 26.83 | 26.62 | 27.24 | 27.24 | 26.85 | 0.40 |
|  |  | **β**-subunits | SmPSB1 | 26.51 | 25.72 | 25.97 | 27.03 | 26.30 | 26.66 | 0.60 |
|  |  |  | SmPSB3 | 27.00 | 26.71 | 25.93 | 27.30 | 27.14 | 27.00 | 0.60 |
|  |  |  | SmPSB4 | 26.73 | 26.58 | 25.76 | 27.50 | 27.44 | 27.08 | 0.98 |
|  |  |  | SmPSB5 | 27.64 | 27.78 | 26.86 | 28.73 | 28.12 | 28.04 | 0.87 |
|  |  |  | SmPSB6 | 26.60 | 27.14 | 26.54 | 28.09 | 27.50 | 27.65 | 0.98 |
|  |  |  | SmPSB7 | 26.21 | 26.32 | 25.51 | 26.73 | 26.48 | 26.10 | 0.43 |
|  | **19S** regulatory particle | **base** subunits | SmRPN1 | 29.39 | 29.44 | 29.81 | 28.98 | 28.84 | 28.95 | -0.62 |
|  |  |  | SmRPN2 | 29.06 | 28.99 | 29.21 | 28.86 | 28.68 | 29.09 | -0.21 |
|  |  |  | SmRPN4 | 28.20 | 28.12 | 28.58 | 27.89 | 28.16 | 28.25 | -0.20 |
|  |  |  | SmRPN6B | 29.38 | 29.35 | 29.64 | 28.96 | 28.66 | 29.02 | -0.57 |
|  |  | **lid** subunits | SmRPN3 | 29.08 | 28.91 | 29.02 | 28.90 | 28.65 | 28.87 | -0.20 |
|  |  |  | SmRPN6 | 29.26 | 29.20 | 29.48 | 28.96 | 29.11 | 29.11 | -0.26 |
|  |  |  | SmRPN12 | 27.35 | 27.27 | 27.71 | 27.21 | 27.11 | 27.34 | -0.23 |
|  |  |  | SmRPN501 | 29.67 | 29.72 | 29.74 | 29.25 | 29.24 | 29.51 | -0.38 |
| **retromer** |  |  | SmVPS35 | 25.66 | 25.61 | 26.04 | 25.61 | 25.51 | 25.97 | -0.07 |
|  |  |  | SmVPS5 | 27.57 | 27.37 | 28.35 | 28.55 | 27.76 | 28.82 | 0.61 |
|  |  |  | SmVPS17 | 26.71 | 26.53 | 27.32 | 26.45 | 26.55 | 26.82 | -0.25 |

25.5 28.4 31.4 34.4 37.4
LFQ intensity (log<sub>2</sub>)
Noticeable subsets of proteins captured in pulldown experiments using eGFP-SmATG8 as bait under pre- and post-processing conditions as compared to the free eGFP control (for LFQ values of free eGFP control see Table S2). For every protein, its name, the complex, and the log<sub>2</sub> transformed label-free quantification (LFQ) intensities for all replicates are indicated. LFQ intensities are color coded (scaled as depicted; scale over all LFQ values in this table and Fig. 2). Additionally, the log<sub>2</sub>-fold changes are given. Negative values indicate a higher abundance under pre-processing conditions, positive values indicate a higher abundance under post-processing conditions. 20 proteins are subunits of the 26S proteasome, with 12 being 20S core components and eight subunits of the 19S regulatory subunit particle. Three proteins are subunits of the retromer complex. VPS: vacuolar protein sorting.

As the proteasome is a large and highly abundant complex, its identification may reflect a non-specific pulldown contamination which might have escaped validation against the wildtype::egfp^ect^ control. However, in *Arabidopsis thaliana* and *S. cerevisiae* the proteasome itself gets ubiquitinated and subsequently degraded by ATG8-mediated autophagy [24,25]. Thus, a similar pathway of autophagy-mediated proteasome clearance may exist in *S. macrospora*, with the proteasome being a genuine SmATG8 interactor. Similarly, emerging evidence indicates a role for the retromer complex in autophagy. For example, in the rice blast fungus *Magnaporthe oryzae*, the retromer regulates autophagy by controlling the delivery of proteases into the vacuole [26]. A similar functional connection between retromer-mediated trafficking and autophagy may exist in *S. macrospora*. Thus, the 26S proteasome and the retromer complex are potential processing-independent SmATG8 interactors.

Further analysis of the captured 26S proteasome homologs revealed a striking pattern: The 26S proteasome is composed of a 20S core and a 19S regulatory particle. The core consists of two heptameric α-rings and two heptameric β-rings. The regulatory particle consists of nine proteins forming the base and nine proteins forming the lid [20,21]. We identified twelve core subunits, six α-subunits (SmPSA) and six β-subunits (SmPSB), as well as four base subunits and four lid subunits (SmRPN). Notably, all 20S core subunits showed slightly higher label-free quantification (LFQ) intensities under post-processing conditions, indicated by positive log_2_-fold changes (Table 1). In contrast, all 19S regulatory subunits showed slightly higher intensities under pre-processing conditions, indicated by negative fold changes (Table 1). While none of the log_2_-fold changes were significant, the clear separation between the enrichment patterns of 20S core subunits and 19S regulatory subunits might indicate an underlying biological mechanism.

### Autophagy components split into pre- and post-SmATG8-processing sets

We sorted all eGFP-SmATG8 co-purified proteins according to their mean log_2_-fold change across both conditions (pre- and post-processing) relative to the wildtype::egfp^ect^ control, thus reflecting their extent of enrichment. SmATG8 itself showed the highest mean log_2_-fold change relative to the wildtype::egfp^ect^ control, i.e. the highest overall enrichment, indicating a high specificity of the pulldown experiment. Additionally, three other autophagy-associated proteins were among the top 10 strongest enriched proteins (Table 2), including the selective autophagy receptor SmNBR1. As SmNBR1 is a known SmATG8 interactor [8], functionality of the pulldown experiment was further confirmed. Other proteins among the top 10 were SmATG3 and SmATG7. Both proteins are predicted to be part of the SmATG8 conjugation system [5,7], and their putative interaction with SmATG8 supports this. Notably, despite the strong overall enrichment of SmNBR1, SmATG3, and SmATG7, all three proteins were specifically enriched only from one of the two conditions (Fig. 1E, Fig. 2).

**Table 2.** Autophagy associated proteins captured under pre- and post-processing conditions sorted according to mean log_2_-fold change over control.

| **name of protein** | **mean log<sub>2</sub>-fold change over free eGFP control** | **#** |
|---|---|---|
| SmATG8 | 11.70 | 1 |
| SmATG3 | 9.22 | 4 |
| SmATG7 | 7.54 | 9 |
| SmNBR1 | 7.02 | 10 |

The proteins were sorted descending according to their mean log<sub>2</sub>-fold change over the control. The # column reflects the respective position in the resulting list.

The pexophagy receptor SmNBR1 was enriched under pre-processing conditions, suggesting that selective autophagy receptors are associated with the PAS before SmATG8 is processed by SmATG4. Notably, two further autophagy-associated proteins were found to be enriched under pre-processing conditions. One of them is the sterol 3-β-glucosyltransferase SmATG26. The ATG26 protein in *Colletotrichum orbiculare* appears to be recruited to the early PAS [27], which aligns with the pre-processing conditions under which we identified the *S. macrospora* homolog. Notably, CoATG26 has been shown to mediate pexophagy [27], and given that the pexophagy receptor SmNBR1 was also enriched during these conditions, it is reasonable to speculate that SmATG26 may also participate in pexophagy in *S. macrospora*. Another pre-processing enriched autophagy protein was the lipid transfer protein SmATG2. Human ATG2 is involved in phagophore initiation by tethering pre-phagophore structures, so-called ATG9-vesicles, to donor membranes. This tethering then enables phospholipid transfer between the membranes [28]. Interestingly, *S. macrospora* SmATG2 was detected exclusively in the SmATG8 pulldown under pre-processing conditions. This suggests that SmATG2 may also be involved in the early steps of autophagy initiation. It is therefore possible that SmATG2 tethers pre-phagophore structures to donor membranes. However, the predicted ATG9 homolog SMAC_08312 [29] was not detected in our pulldown, although ATG9 is a functional partner of ATG2 in other organisms [28].

In contrast to the aforementioned proteins, the autophagy proteins SmATG4, SmATG3 and SmATG7 were enriched under post-processing conditions. This suggests that SmATG3 and SmATG7 preferentially interact with SmATG8 after it has been processed by SmATG4, supporting their proposed functions in the SmATG8-PE conjugation cascade. Although SmATG3 and SmATG7 were also captured under pre-processing conditions, SmATG4 was detected exclusively under post-processing conditions, as expected from the deletion of *Smatg4* in the respective strain. Notably, homologs of all components of the second ubiquitin-like conjugation system (ATG12 – SMAC_06998, ATG10 – SMAC_04841, ATG5 – SMAC_08343, ATG16 – SMAC_00084 according to Werner [29]) were not detected in our pulldown data.

Taken together, the combined analysis of pre- and post-processing SmATG8 interactomes revealed differences in the association of autophagy-related proteins with SmATG8, depending on its processing state. Under pre-processing conditions, SmATG8 co-purified preferentially with the (putative) pexophagy components SmNBR1 and SmATG26 as well as the likely lipid-transfer protein SmATG2. In contrast, under post-processing conditions, SmATG8 co-purified preferentially with the conjugation cascade components SmATG3 and SmATG7 (Fig. 2). These findings suggest that SmATG8-associated protein profiles differ depending on its processing state, although indirect effects of impaired autophagy cannot be excluded.

### The SmATG8 pre-processing interactome is enriched for regulatory proteins

Having analyzed the enrichment distribution of autophagy-associated proteins, we wanted to know whether further putative SmATG8 interactors also showed SmATG8-processing dependent enrichment. Our analysis revealed that this was indeed the case. We first looked at proteins that preferentially co-purified with SmATG8 in the pre-processing strain (Fig. 1E, Fig. 3). For detailed information including tandem mass spectrometry (MS/MS) counts, LFQ intensities, unique peptides, log_2_-fold changes, and robustness analysis screens against SmATG8 enrichment see Tables S4, and S7.

Among the pre-processing specific enriched proteins are four interesting “stand-alone” candidates, i.e. proteins without an established association with other complexes or groups mentioned later.

The pre-processing specific SmATG8 co-enriched protein SMAC_04900 has no close homologs in fungi. However, since it is a putative ankyrin repeat domain-containing protein and was exclusively captured under pre-processing conditions, it is an interesting candidate. The presence of an ankyrin repeat domain was confirmed through an InterProScan5 search [30] and thus we termed the protein SmANKRD. Ankyrin repeat proteins often mediate protein-protein interactions [31], making them putative scaffolds and receptors. Since the known selective autophagy receptor SmNBR1 was also pre-processing enriched, SmANKRD may represent a novel selective autophagy receptor.

SMAC_06591 is SmATG8 co-enriched under pre-processing condition and currently uncharacterized as the BLASTp search returned no homologous hits. Nevertheless, SMAC_06591 is an interesting candidate because, despite its enrichment under pre-processing conditions, it also showed very high overall enrichment (the second best hit after SmATG8, Table S2). Therefore, SMAC_06591 might be a novel species-specific SmATG8 interactor.

The SmATG8 co-enriched target of rapamycin 2 (SmTOR2) was classified as non-robust when taking the pre-processing enrichment of SmATG8 itself into account. However, since SmTOR2 peptides were found exclusively under pre-processing conditions, it remains a candidate for the pre-processing SmATG8 proteome. *S. pombe* Tor2 is required for growth under physiological conditions but is inactivated under nitrogen starvation. Furthermore, it is part of the *S. pombe* Tor complex 1 (TORC1), which regulates autophagy [32]. Therefore, the identification of SmTOR2 in the SmATG8 environment suggests the existence of similar TORC-dependent autophagy-regulation mechanisms in *S. macrospora*.

Another pre-processing enriched protein is the vacuolar aminopeptidase 1 (SmAPE1), which was also classified as non-robust. However, as peptides of SmAPE1 were detected in all replicates of both pre- and post-processing conditions, we nevertheless consider it a potential SmATG8 interactor. In *S. cerevisiae*, Ape1 is a cargo of the cytoplasm-to-vacuole targeting (Cvt) pathway, a selective autophagy pathway that transports vacuolar hydrolases from the cytoplasm to the vacuole [10]. The identification of SmAPE1 in our pulldown suggests the existence of a similar pathway in *S. macrospora*.

Besides the “stand-alone” candidates, we captured pre-processing specific proteins belonging to different complexes and functional groups.

Casein kinase 2 (CK2) homologs are ubiquitous serine/threonine-specific protein kinases that are usually tetrameric enzymes, consisting of two α-subunits (α_2_ or α’_2_ or αα’) and two β-subunits (β_2_ or ββ’) [33]. In our pulldown experiment, we identified SmCK2-α, SmCK2-β1, and SmCK2-β2. All of them were enriched under pre-processing conditions, suggesting that *S. macrospora* CK2 preferentially interacts with SmATG8 before its processing. In human cells, CK2 phosphorylates the selective autophagy receptor TEX264, which is a critical step for its interaction with ATG8 [34]. Even though this only establishes an indirect relationship between CK2 and ATG8, it suggests that CK2 plays a role in human autophagy. Therefore, it seems possible that *S. macrospora* CK2 is involved in autophagy.

The coat protein complex I (COPI) consists of seven subunits, α to ζ (including β’). COPI-vesicles are involved in trafficking within the Golgi and in retrograde trafficking back to the endoplasmic reticulum [35]. Remarkably, we identified homologs of all seven COPI subunits to be enriched under pre-processing conditions, two being classified as non-robust and five as robust when taking the SmATG8 enrichment into account. Thus, we suggest that SmATG8 preferentially interacts with the COPI coat before being processed by SmATG4. In humans, the depletion of COPI subunits causes accumulation of autophagosomes and β’-COP deletion specifically increases the lipidation of the microtubule-associated protein 1 light chain 3 (LC3), the human ATG8 homolog [36]. The recovery of all components of the putative SmCOPI-complex indicates a similar functional connection between SmATG8 and the SmCOPI-complex in *S. macrospora*. Together with the processing-independent capture of the retromer components discussed earlier (Fig. 1E, Table 1), these findings suggest potential crosstalk between SmATG8 dependent autophagy and endosome trafficking.

Ribosome-associated quality control (RQC) comprises mechanisms conserved from bacteria to human, which resolve stalled ribosomes and their associated nascent polypeptides [37]. Interestingly, we found three RQC-associated proteins to be pre-processing enriched, namely the RQC trigger complex helicase 2 (SmRQT2), the ribosome quality control complex subunit 1 (SmRQC1), and the E3 ubiquitin-protein ligase listerin (SmLTN1). Notably, two of them – the SmRQT2 and SmLTN1 – were detected exclusively under pre-processing conditions. One aspect of the RQC system is ribophagy, i.e. the selective autophagic degradation of ribosomes [38]. In *S. cerevisiae*, the ribosomal protein large subunit 12 (Rpl12) acts as selective autophagy receptor for ribophagy. BLASTp searches revealed SMAC_04007 to be a potential homolog of Rpl12 in *S. macrospora*. However, SMAC_04007 was not detected among the SmATG8 co-enriched proteins in this pulldown experiment. Nevertheless, the presence of RQC associated proteins in this pulldown experiment supports the assumption of a ribophagy-like process in *S. macrospora* [39].

Another group of putative SmATG8 interactors were 13 proteins associated with ubiquitin. These include one ubiquitin-activating E1, one ubiquitin-conjugating E2, and six ubiquitin-ligating E3 enzymes. Furthermore, we captured one enzyme that promotes and one enzyme that inhibit E3 ubiquitin-ligases, as well as two deubiquitinating enzymes (DUBs). Lastly, we captured the DNA damage-inducible protein 1 (SmDDI1) which shuttles proteins for ubiquitin-dependent degradation by the proteasome [40]. Additional information about the roles of the homologs within the ubiquitin system can be found in Table S8. Of the 13 captured proteins, six were equally captured under both conditions, six were enriched under pre-processing conditions (three of them classified as non-robust), and one was enriched under post-processing conditions (Fig. 1E). Thus, even though E3 ubiquitin ligases were preferentially enriched under pre-processing conditions, ubiquitin associated proteins in general co-purified with SmATG8 under both conditions. This is consistent with our finding of the 26S proteasome as a potential processing-independent SmATG8 interactor as well as with the broad role of ubiquitin in autophagy. On the one hand, ubiquitination is important for cargo recognition in selective autophagy. On the other hand, the core autophagy machinery itself can be ubiquitinated, thereby regulating the autophagic flux [41].

Taken together, the pre-processing SmATG8 interactome, i.e. the interactome identified prior to processing of SmATG8 by the protease SmATG4, comprised a multitude of proteins and protein complexes involved in cellular regulation, protein quality control, and vesicular trafficking. These findings suggest that SmATG8 under pre-processing conditions may be associated with a broad range of regulatory processes.

### The SmATG8 post-processing interactome is enriched for actin-capping proteins and oxidoreductases

In contrast to the pre-processing-specific interactome, the post-processing-specific interactome showed a substantial lack of diversity. Mainly two distinct protein groups came up, namely F-actin-capping subunits and oxidoreductases (Fig. 1E, Fig. 3). For detailed information including MS/MS counts, LFQ intensities, unique peptides, and log_2_-fold changes see Tables S5, and S7.

The first group of proteins enriched under post-processing conditions comprised the F-actin-capping subunits SmCAPZα and SmCAPZβ. The respective mammalian homologs have a role in the actin capping process provided by CAPZ during autophagy. In mammalian cells, actin is required for different steps of autophagosome formation. Furthermore, knockdown of the β-subunit-encoding gene *capzb* reduces autophagic activity. Interestingly, processing of the mammalian ATG8 homolog LC3 remains unaffected in these *capzb* knockdown cells, indicating that autophagy is impaired at a step after LC3 processing [42]. Thus, the mammalian findings support a functional role for F-actin-capping subunits in the post-processing SmATG8 interactome.

The second group of proteins enriched under post-processing conditions comprised eight oxidoreductases, four of which were even exclusively captured under post-processing conditions. The diversity of oxidoreductases identified in the post-processing-specific interactome may indicate the presence of autophagic cargo, potentially including peroxisomes targeted for degradation via pexophagy. The putative presence of peroxisomal cargo within the captured material is further supported by the previously mentioned identification of SmNBR1 and SmATG26 (Fig. 2), two proteins (putatively) associated with pexophagy.

Overall, the post-processing interactome, i.e. the interactome identified after processing of SmATG8 by the protease SmATG4, comprised the putative phagophore-shaping factors SmCAPZα and SmCAPZβ, alongside a diverse set of proteins potentially representing autophagic cargo.

### SmATG8 shows versatile interactions, many of which are processing dependent

In summary, our data reveal a broad and diverse set of proteins associated with SmATG8 (Fig. 1E). In addition to core autophagy-related proteins, the pulldown experiment identified a wide range of proteins and complexes with functions extending beyond canonical autophagy. Several of the respective complexes have previously been implicated in the regulation of autophagy in other organisms, including TORC1, CK2, and actin-capping proteins. Other identified proteins and complexes are associated with cellular homeostasis, such as the ubiquitin system, ribosome-associated quality control (RQC), and the proteasome, or are involved in vesicular trafficking, including the retromer and COPI. These findings are consistent with observations from other organisms, where ATG8 homologs were shown to participate not only in autophagy but also in non-autophagic processes, including vesicle fusion and transport to the vacuole [18]. Comparison of the pre- and post-processing-specific interactomes further revealed that approximately 28 % of the putative SmATG8 interactors were sensitive to the processing state of SmATG8. This indicates that proteolytic processing by SmATG4 and the subsequent conversion of SmATG8 into its conjugation-competent form may substantially alter its interaction landscape. Particularly, the differential enrichment of autophagy-related proteins and COPI components suggests a potential connection between SmATG8 maturation and vesicular trafficking. Together, these findings highlight SmATG8 as a central interaction hub whose binding partners are dynamically regulated by its processing state, potentially allowing SmATG8 to engage with distinct cellular pathways during autophagy. Further investigation of the identified interactions and their processing- and lipidation-dependent regulation will be essential to understand the molecular mechanisms by which SmATG8 connects autophagy with other cellular processes in *S. macrospora*.

## Materials and Methods

### Strains and strain cultivation

*S. macrospora* strains used in this study are the sample strains ΔSmatg4::egfp-Smatg8^ect^ and ΔSmatg8::egfp-Smatg8^ect^ which ectopically (ect) express eGFP-SmATG8 under control of the endogenous *Smatg8* promoter and the control strain wildtype::egfp^ect^ which expresses eGFP under control of the constitutive *glyceraldehyde-3-phosphate dehydrogenase* (*gpd*) promoter [6].

Cultivation of *S. macrospora* strains occurred under constant light at 27 °C on solid biomalt maize medium (BMM) (0.8 % [w/v] biomalt extract, 2.5 % [w/v] maize flour, pH 6.5) supplemented with 50 µg/ml nourseothricin (Jena Bioscience, AB-102-25G) and 110 U/ml hygromycin B (EMD Millipore, 400051-10MU) if required.

### Protein extraction

For protein extraction, the strains were inoculated in liquid BMM medium without antibiotics. For this, six mycelium covered agar-pieces of approximately 0.25 cm^2^ were placed in a large petri dish (150 mm) filled with ∼50 ml BMM and incubated under constant light at 27 °C. For each strain, 20 plates were inoculated. After three days, the agar-pieces were removed, the mycelium was harvested and squeezed dry. Subsequently, the mycelium was frozen and mortared in liquid nitrogen. Per gram mycelium-powder, 500 µl lysis buffer were added (10 mM Tris [pH 7.5], 150 mM NaCl, 0.5 mM EDTA [pH 8.0], 1 mM PMSF, 2 mM DTT, 0.5 % Nonidet® P40 [AppliChem, A2239,0025], 2x cOmplete Tablets EDTA-free, EASYpack [Roche, 04 693 132 001], 1x PhosSTOP EASYpack [Roche, 04 906 837 001]). After mixing thoroughly, samples were centrifuged for 20 min at 10,000 x g and 4 °C. The resulting supernatants were transferred to fresh tubes and centrifugation was repeated for 10 min at 3,220 x g and 4 °C to remove remaining solids. For ΔSmatg4::egfp-Smatg8^ect^, the resulting clear protein extract was equally distributed into fresh tubes to generate technical replicates. As a preceding western blot (Fig. S1) had indicated a high amount of free eGFP and a relatively low amount of eGFP-SmATG8 for the ΔSmatg8::egfp-Smatg8^ect^ strain, the respective protein extract was concentrated using a Spin-X UF 6 30k column (Corning, 431484) before being split into technical replicates. For ΔSmatg4::egfp-Smatg8^ect^ and ΔSmatg8::egfp-Smatg8^ect^ protein extraction as well as subsequent eGFP-trap purification and LCMS analysis were performed in parallel. A western blot accompanying protein extraction and eGFP-trap can be found in Fig. S2A. Proteins from wildtype::egfp^ect^ were prepared, purified and measured in an additional experiment. For this strain, 3 times 7 plates filled with ∼50 ml liquid BMM were inoculated with eight agar pieces each and incubated as described above. Each set of seven plates was harvested and subsequently prepared separately, resulting in biological replicates. A western blot accompanying protein extraction and eGFP-trap can be found in Fig. S2B.

### eGFP-trap and LCMS sample preparation

For enriching free eGFP or eGFP-SmATG8 and its interactors, eGFP-trap co-IP experiments were performed. For each replicate, 18 µl GFP-Trap® Magnetic Agarose (ChromoTek, gtma-20) were washed with 315 µl ice-cold washing buffer (10 mM Tris [pH 7.5], 150 mM NaCl, 0.5 mM EDTA [pH 8.0], 1 mM PMSF, 2x cOmplete Tablets EDTA-free, EASYpack [Roche, 04 693 132 001]). Subsequently, 900 µl protein extracts were added per 18 µl beads. The samples were incubated for 2.5 h at 4 °C on a rotating wheel. Afterwards, the supernatant was removed and the beads were washed two times with washing buffer. After washing, the beads were supplemented with 45 µl 1x loading dye (Thermo Fisher Scientific, R1161) and incubated for 5 min at 65 °C. Subsequently, 25 µl supernatant of each replicate were applied to a sodium dodecyl sulfate (SDS)-PAGE gel and briefly separated. All further steps – fixation of the SDS-gel, in-gel digestion with trypsin, and C18 StageTipping – were performed as described in Hollstein et al. [43]. In-gel digestion is based on Shevchenko et al. [44] and C18 StageTipping is based on Rappsilber et al. [45].

### LCMS analysis

LCMS analysis was performed by the Service Unit LCMS Protein Analytics of the Göttingen Center for Molecular Biosciences (GZMB) of the Georg-August-University of Göttingen as described in Hollstein et al. [43].

The mass spectrometry proteomics datasets generated and analyzed for this study have been deposited to the ProteomeXchange Consortium via the PRIDE partner repository [46] with the dataset identifier PXD084596.

### Data evaluation and statistical analysis

The LCMS raw files were analyzed using MaxQuant (v1.6.10.43). An overview of the configuration is indicated in Table 3, while the detailed information can be found in the mqpar.xml file (Data S1). As protein input sequences, a modified variant of the “*S. macrospora* protein sequences version 4” [47] was used. This modified variant contains the full length SmATG8 sequence information but also the processed SmATG8, lacking the C-terminal DFETA motif.

**Table 3.**
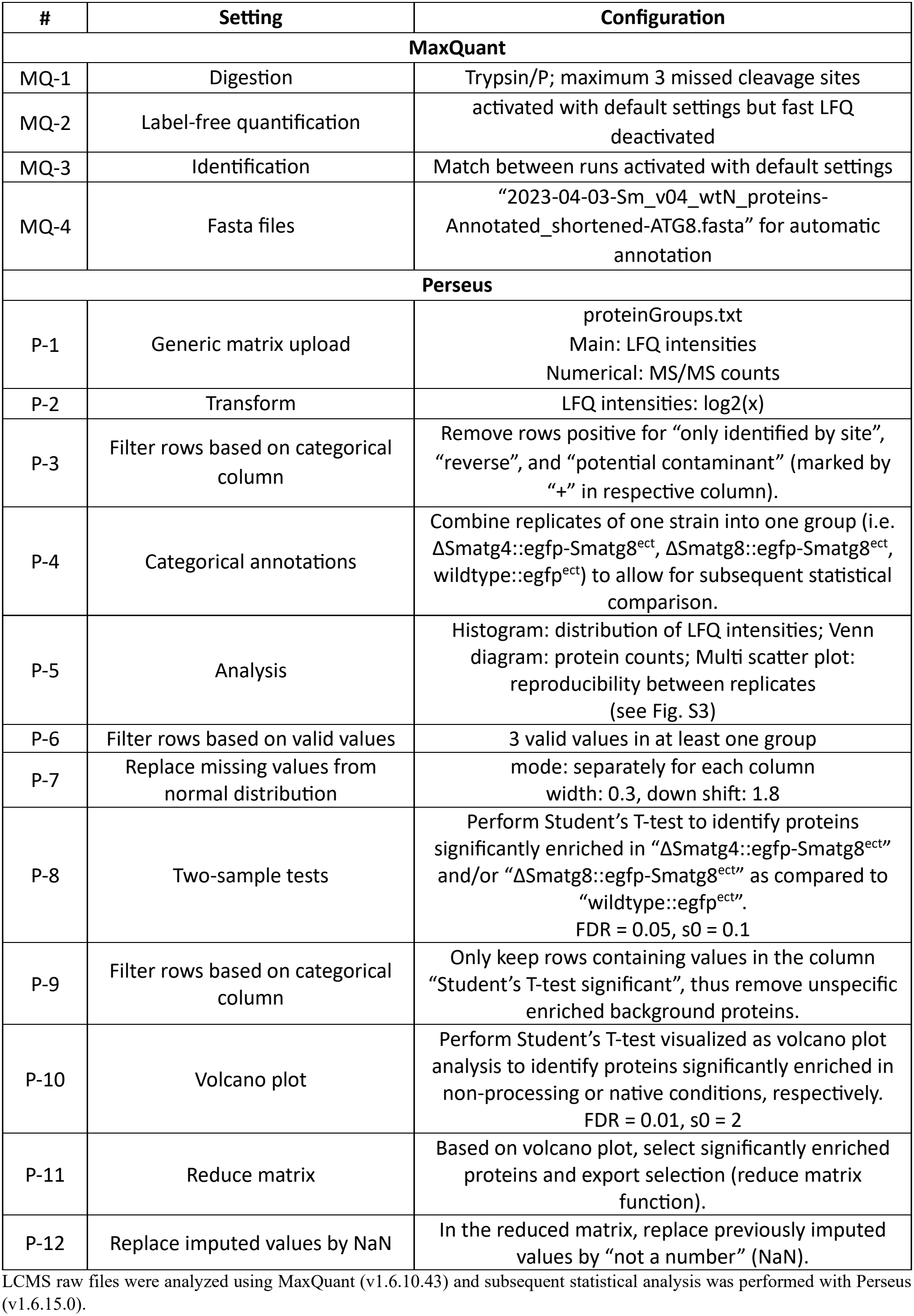
LCMS data processing.

The peptide information was obtained from the “evidence.txt” file using Perseus (v1.6.15.0). Statistical evaluation was performed with Perseus (v1.6.15.0) as indicated in Table 3.

Quality control plots produced in the analysis in step P-5 (Table 3) can be found in Fig. S4.

All proteins that passed the valid value filter are listed in Table S1. The table shows joined data from steps P-6 and P-7 (Table 3), namely LFQ values before and after imputation, MS/MS counts, unique peptides, and sequence coverage.

All proteins significantly enriched over the free eGFP control, i.e. the data resulting from step P-9 (Table 3), are listed in Table S2. The table shows LFQ values before and after imputation, MS/MS counts, unique peptides, and the results of both Student’s T-tests (ΔSmatg4::egfp-Smatg8^ect^ compared to wildtype::egfp^ect^ and ΔSmatg8::egfp-Smatg8^ect^ compared to wildtype::egfp^ect^). Proteins were sorted according to the mean log_2_-fold change of both tests (i.e. whether they are SmATG8 specific).

All proteins of Table S2 that showed no significantly different enrichment between ΔSmatg4::egfp-Smatg8^ect^ and ΔSmatg8::egfp-Smatg8^ect^ in the volcano plot analysis (step P-10, Table 3) are listed in Table S3 as processing-independent enriched proteins (466 proteins). Proteins were sorted according to the log2-fold change from the volcano plot analysis.

For downstream analysis of proteins enriched in one sample strain as compared to the other, the respective matrices resulting from steps P-11 and P-12 (Table 3) were transferred to Excel (Tables S4 and S5). Proteins were sorted according to the log_2_-fold change from the Volcano plot analysis (i.e. whether they are condition specific).

All proteins present in Tables S3-S5 were annotated by homology search against curated reference proteins using the BLAST+ software (v2.17.0). Searches were performed against the UniProtKB/Swiss-Prot database (swissprot, obtained from the National Center for Biotechnology Information [NCBI] FTP server; release of 14 July 2026), run locally with default parameters (BLOSUM62 substitution matrix, default gap penalties and composition-based statistics, expect threshold 10). A name was transferred only where the alignment was statistically significant, defined as an e-value ≤ 0.01; queries whose best alignment fell below this criterion were recorded as having no significant hit and left unannotated. The Python script for the annotation pipeline can be found in Data S2. The local search procedure was validated against the subset of proteins for which results from manual NCBI web BLASTp searches were already available. The generated list was used as basis to identify biologically interesting candidates. For all candidates, BLAST searches were repeated manually to verify correctness. Searches were performed on 23 July 2026 using the NCBI BLASTp online tool. Searches occurred against the UniProtKB/Swiss-Prot database with all other values set to default. During manual curation, always the top hit was chosen with the following exceptions: Fungal homologs were preferred over non-fungal homologs, and defined names were preferred over names containing the prefix “putative” or “possible”. All e-values were below 1e-5. The manual results are stored in Table S6 together with the name each protein is referred to throughout the text.

Based on the BLASTp annotations, biologically interesting candidates were chosen manually. All candidates were sorted into one of three categories: processing independent, pre-processing enriched, and post-processing enriched (Table S7).

Since the bait itself, SmATG8, showed a pre-processing shift, all pre-processing enriched proteins were additionally tested for robustness against the bait (Table S4). Therefore, the log_2_-fold change of SmATG8 was subtracted from the log_2_-fold change of the pre-processing enriched proteins. Only proteins with fold-changes exceeding the smallest significant change in Table S4 were deemed “robust.” Post-processing enriched proteins were not tested in this way, because the same treatment can only increase their log_2_-fold change values and thus the current values are probably conservative estimates.

## Abbreviations

IATG: autophagy related
IBLAST: basic local alignment search tool
IBLASTp: protein BLAST
IBMM: biomalt maize medium
ICK2: casein kinase 2
Ico-IP: co-immunoprecipitation
ICOPI: coat protein complex I
Iect: ectopically
IEDTA: ethylenediaminetetraacetic acid
eGFP: enhanced green fluorescent protein
IFDR: false discovery rate
LC3: microtubule-associated protein 1 light chain 3
LCMS: mass spectrometry coupled to liquid chromatography
LFQ: label-free quantification
MS/MS: tandem mass spectrometry
NaN: not a number
NBR1: neighbor of BRCA1 gene 1
NCBI: National Center for Biotechnology Information
PAS: phagophore assembly site
IPE: phosphatidylethanolamine
RQC: ribosome-associated quality control

## CRedIT author statement

SG: Conceptualization, Data curation, Investigation, Methodology, Visualization, Writing – original draft, Writing – review & editing. KS: Investigation, Methodology, Resources, Writing – review & editing. OV: Investigation, Methodology, Resources, Writing – review & editing. SP: Funding acquisition, Project administration, Resources, Supervision, Writing – review & editing.

## Acknowledgements

We thank Dr. Blagovesta Popova for proofreading this manuscript.

## Declaration of generative AI use

As mentioned in the methods, all proteins listed in Tables S3-S5 were annotated by homology search against curated reference proteins. Sequence retrieval, execution of the BLASTp searches, parsing of the search output and compilation of the annotation tables were carried out with the assistance of Claude (Anthropic), a large language model, operating in an agentic mode with access to a command-line environment. The model was used to generate and execute the analysis scripts and to assemble the result tables; all sequence alignments and associated statistics were produced by the BLAST+ software (v2.17.0) itself and not by the language model. Searches were performed against the UniProtKB/Swiss-Prot database (swissprot, obtained from the National Center for Biotechnology Information [NCBI] FTP server; release of 14 July 2026), run locally with default parameters (BLOSUM62 substitution matrix, default gap penalties and composition-based statistics, expect threshold 10). A name was transferred only where the alignment was statistically significant, defined as an expect value ≤ 0.01; queries whose best alignment fell below this criterion were recorded as having no significant hit and left unannotated. The local search procedure was validated against the subset of proteins for which results from manual NCBI web BLASTp searches were already available. All subsequent steps were performed manually by the authors.

Claude was also used to generate the cell fill colors of the LFQ tables and the accompanying color-scale legend. The model generated and executed Python scripts that read the LFQ values from the figure file, mapped them linearly onto a color ramp between the two endpoint colors specified by the authors (#F9DDFF and #CC00FF), and applied the resulting fills to the table cells; cells without a quantified value (NaN) were left unfilled. A single scale spanning all 172 values of both tables (25.4698 to 37.3894, log2 LFQ intensity) was used, so that colors are directly comparable between the two tables. The matching legend was rendered as a gradient bar with Matplotlib, with axis ticks placed at five evenly spaced positions across the scale and labeled with the corresponding values rounded to one decimal place. All color assignments follow deterministically from the measured LFQ values; no data values were generated or altered by the language model.

