## Supplementary Figures for "SmATG4 dependent processing reshapes the SmATG8 interactome in the filamentous fungus *Sordaria macrospora*"

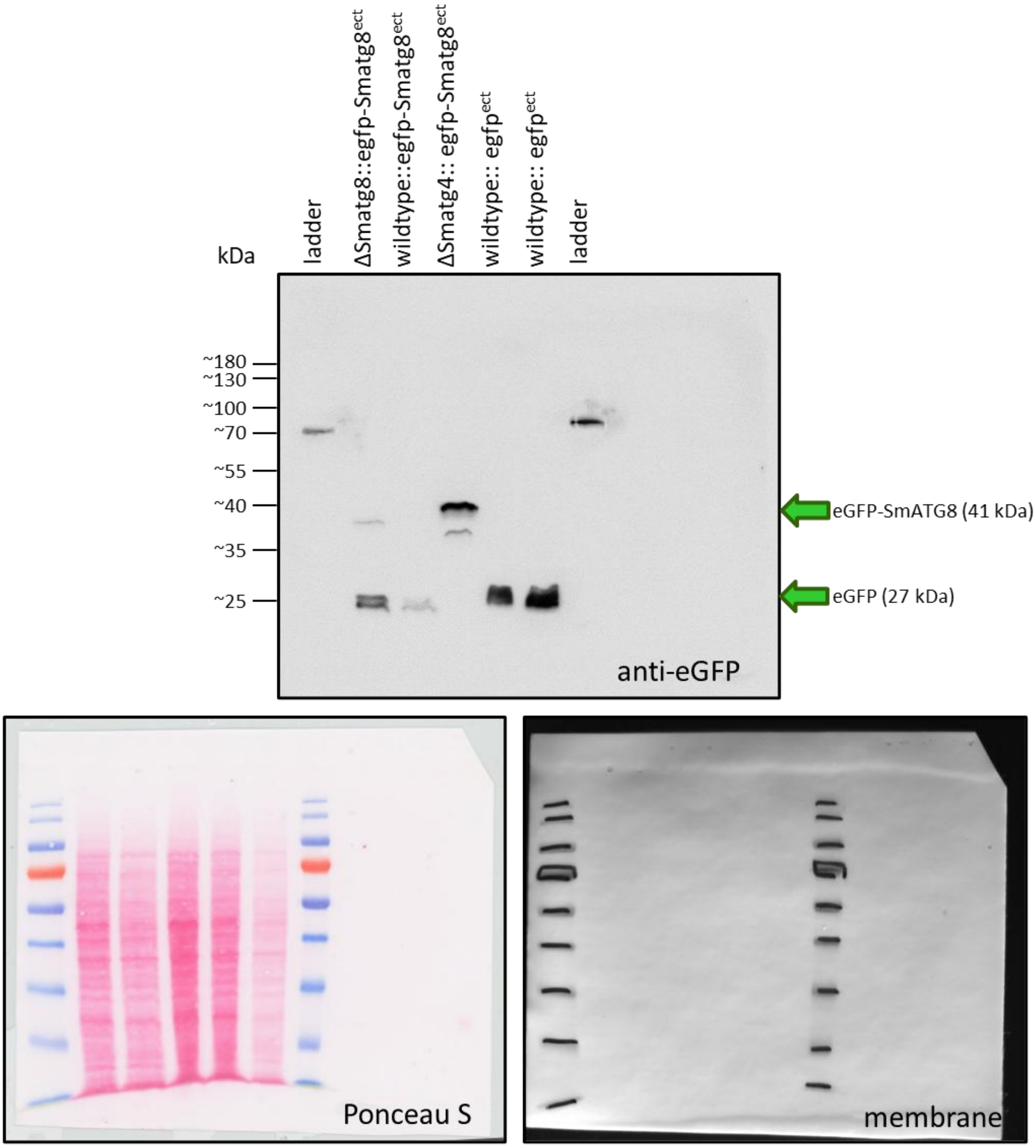


**Figure S1.** Western blot detection of eGFP-SmATG8 and free eGFP, full membrane. Expression of eGFP-SmATG8 is controlled by the endogenous *Smatg8* promoter. Expression of eGFP is controlled by the constitutive *gpd* promoter. Strains were grown in liquid BMM medium for 3 days at 27 °C. Ponceau S (Sigma-Aldrich, P3504) staining of the membrane served as loading control. Western blotting was performed using a monoclonal rat anti-GFP antibody (Chromotek, 3h9-100) as primary antibody and a goat anti-rat HRP conjugate (Invitrogen, 62-9520) as secondary antibody. Detection occurred with the WesternBright Chemilumineszenz Substrat (Biozym Biotech Trading GmbH, 541004). As ladder, PageRuler™ prestained protein ladder (Thermo Fisher Scientific, 26620) was used. ect, ectopically integrated

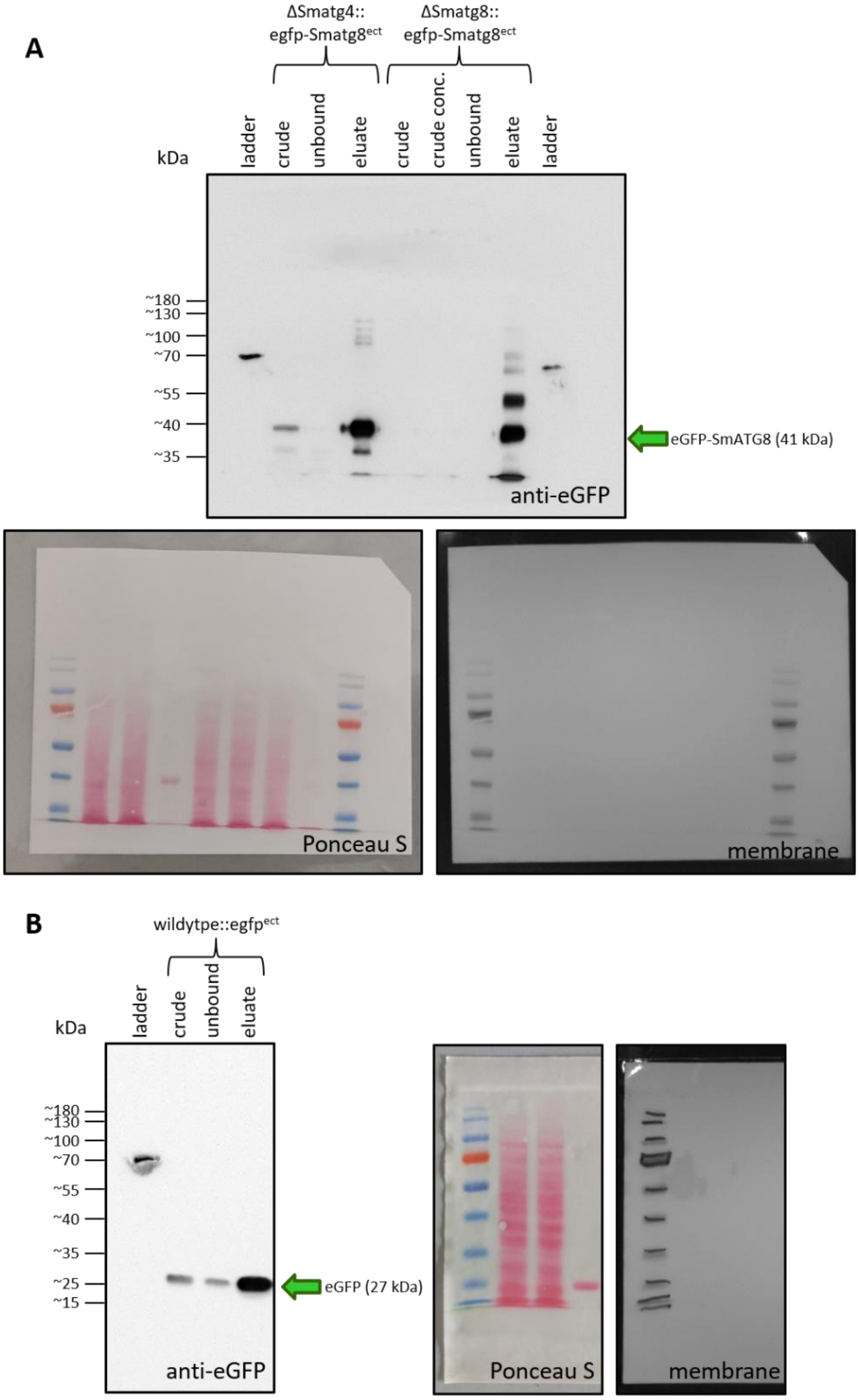



**Figure S2.** Western blot detection of eGFP-SmATG8 and free eGFP during pulldown experiments, full membrane. Strains were grown in liquid BMM medium for 3 days at 27 °C. Ponceau S (Sigma-Aldrich, P3504) staining of the membraned served as loading control. Western blotting was performed using a monoclonal rat anti-GFP antibody (Chromotek, 3h9-100) as primary antibody and a goat anti-rat HRP conjugate (Invitrogen, 62-9520) as secondary antibody. Detection occurred with the WesternBright Chemilumineszenz Substrat (Biozym Biotech Trading GmbH, 541004). As ladder, PageRuler™ prestained protein ladder (Thermo Fisher Scientific, 26620) was used. As ladder, PageRuler™ prestained protein ladder (ThermoFisher Scientific) was used. **(A)** Expression of eGFP-SmATG8 is controlled by the endogenous *Smatg8* promoter. For both strains the blot shows the crude protein extract (“crude”), the unbound fraction over the GFP-Trap beads (“unbound”) and the eluate from the beads, i.e. the input for LCMS analysis (“eluate”). For ΔSmatg8::egfp-Smatg8$^{ect}$ the blot additionally shows the concentrated crude (crude conc.). Representative for all replicates of the respective strain, replicate 3 is shown for ΔSmatg4::egfp-Smatg8$^{ect}$ and replicate 1 for ΔSmatg8::egfp-Smatg8$^{ect}$. **(B)** The blot shows the crude protein extract (“crude”), the unbound fraction over the GFP-Trap beads (“unbound”) and the eluate from the beads, i.e. the input for LCMS analysis (“eluate”). Representative for all replicates, replicate 3 is shown. ect, ectopically integrated

**A**

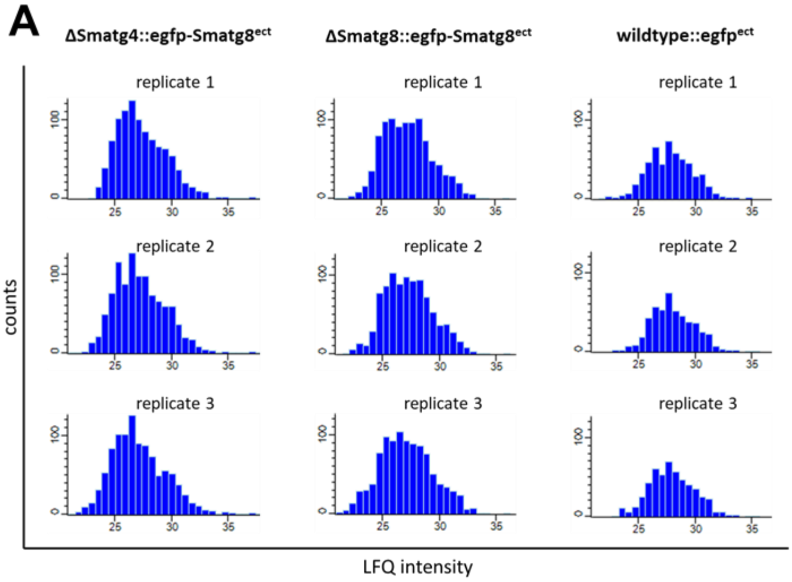


**B**

| name | | protein count |
| --- | --- | --- |
| ΔSmatg4::egfp-Smatg8$^{ect}$ | replicate 1 | 1023 |
| | replicate 2 | 1062 |
| | replicate 3 | 1061 |
| ΔSmatg8::egfp-Smatg8$^{ect}$ | replicate 1 | 1007 |
| | replicate 2 | 971 |
| | replicate 3 | 1037 |
| wildytpe::egfp$^{ect}$ | replicate 1 | 560 |
| | replicate 2 | 514 |
| | replicate 3 | 536 |

**C**

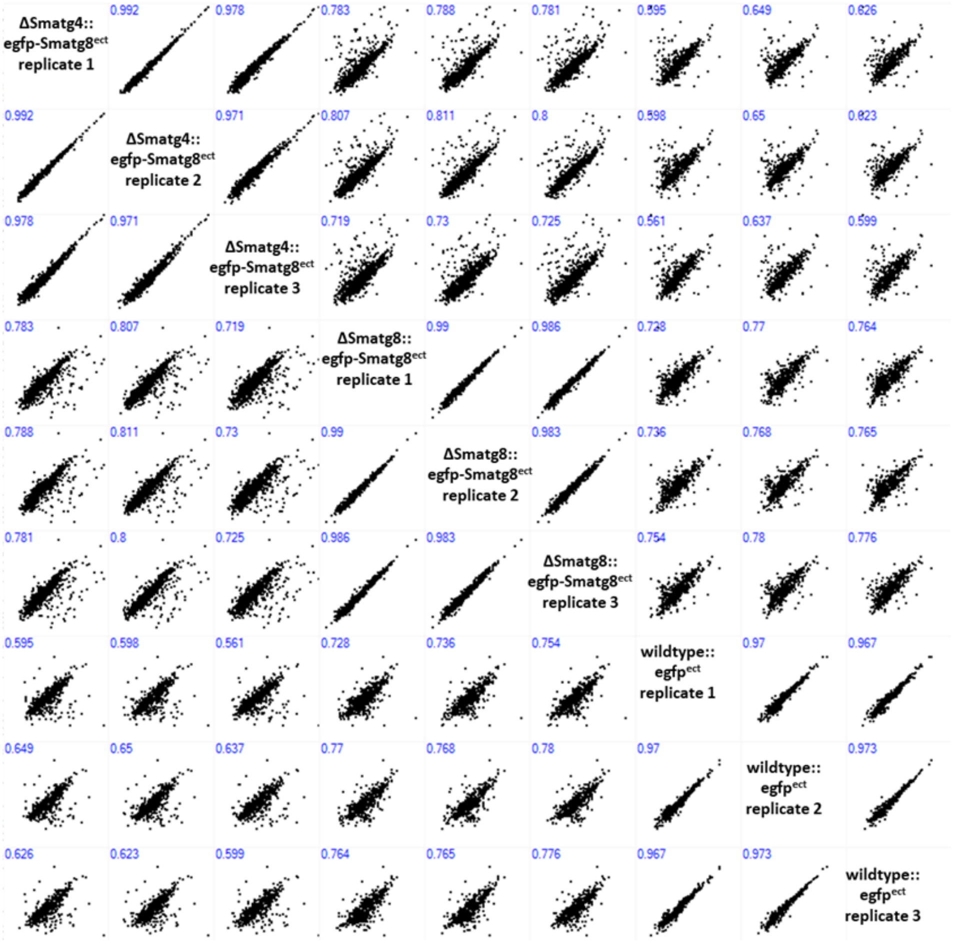


**Figure S3.** Quality control of the LCMS data. Plots were generated in Perseus v1.6.15.0 (Table 3, step P-5) from log2-transformed LFQ intensities after removal of contaminants, reverse hits and proteins only identified by site, i.e. before valid-value filtering and imputation. Three replicates each of ΔSmatg4::egfp-Smatg8$^{ect}$, ΔSmatg8::egfp-Smatg8$^{ect}$ and wildtype::egfp$^{ect}$ are shown. (**A**) Histograms of log2 transformed LFQ intensities (x-axis) and the number of proteins per intensity bin (y-axis) for each replicate. (**B**) Number of proteins with a quantified LFQ intensity per replicate. (**C**) Pairwise scatter plots of log2 transformed LFQ intensities between all replicates. Blue numbers give the Pearson correlation coefficient of each pair. ect, ectopically integrated; LFQ, label-free quantification.
